# Vasoinhibin inhibits protease-activated receptor-mediated angiogenesis and tumor progression

**DOI:** 10.64898/2026.12.11.773410

**Authors:** Magdalena Zamora, Juan Pablo Robles, Alma Lorena Pérez, Gonzalo Martínez de la Escalera, Carmen Clapp

## Abstract

Vasoinhibin is a proteolytic fragment of the hormone prolactin that inhibits angiogenesis and tumor growth by suppressing endothelial cell responses to multiple proangiogenic factors. Protease-activated receptors (PARs) promote angiogenesis and tumor progression. The finding that thrombin both cleaves prolactin to generate vasoinhibin and activates PARs led us to investigate whether vasoinhibin modulates PAR-induced cellular responses. Here, we show that vasoinhibin, acting through integrin α5β1, inhibits thrombin-induced endothelial cell proliferation, migration, invasion, and permeability. Moreover, vasoinhibin inhibits thrombin-induced proliferation, migration, and invasion in breast, prostate, and melanoma cancer cell lines, as well as experimental lung metastasis by melanoma cells, providing the first evidence of a direct inhibitory effect of vasoinhibin on tumor cells. Vasoinhibin also inhibits cancer-cell responses induced by PAR1, PAR2, and PAR4 agonists, extending its activity beyond thrombin to other PAR-activating proteases. These findings identify vasoinhibin as a downstream inhibitor of PARs with the potential to influence vascular biology, tumor progression, and other physiological and pathological processes regulated by PARs.

## Introduction

Protease-activated receptors (PARs) are a family of four G protein-coupled receptors activated by proteolytic cleavage, which exposes an intramolecular tethered ligand [1–3]. Thrombin, the best-characterized PAR agonist, is a key effector protease in the coagulation cascade, contributing to platelet activation, fibrin clot formation, and vascular repair following injury [2]. Beyond hemostasis, thrombin regulates several physiological and pathological processes through PAR activation. In particular, thrombin promotes angiogenesis, increases vascular permeability, and stimulates inflammatory responses [1, 2, 4]. In cancer, increased thrombin generation promotes PAR-mediated tumor cell proliferation, invasion, and metastasis [4–6].

Proteases can also regulate cellular signaling by cleaving a variety of substrates, including hormones [7]. Prolactin, the pituitary hormone essential for lactation, is cleaved by different proteases [8], including thrombin [9], to generate vasoinhibin, a family of prolactin-derived fragments that inhibit endothelial cell proliferation, migration, and permeability in response to VEGF, bFGF, IL-1β, and bradykinin [8]. These vascular effects are mediated by the HGR motif (H_46_-G_47_-R_48_) of vasoinhibin through binding to integrin α5β1 on the endothelial cell surface [10, 11].

Furthermore, vasoinhibin suppresses tumor growth and vascularization in several experimental cancer models. Because vasoinhibin does not affect basal tumor cell proliferation *in vitro*, its antitumor effects have traditionally been attributed to inhibition of tumor angiogenesis and other vascular processes rather than to direct actions on cancer cells [12–16].

The finding that thrombin cleaves prolactin to generate vasoinhibin [9] suggests a potential counterregulatory mechanism whereby vasoinhibin may oppose thrombin-mediated PAR signaling in angiogenesis and tumor progression. However, whether vasoinhibin modulates thrombin-induced cellular responses remains unknown. Here we investigated whether vasoinhibin inhibits thrombin-induced stimulation of proliferation, migration, and invasion in endothelial and tumor cells, and explored the underlying mechanism.

## Results

### Vasoinhibin inhibits thrombin-induced angiogenic and permeability responses in endothelial cells

Because endothelial cells are established targets of both thrombin and vasoinhibin, we first examined whether vasoinhibin modulates thrombin-induced angiogenic and permeability responses in primary cultures of human umbilical vein endothelial cells (HUVECs). Thrombin stimulated endothelial proliferation, which was inhibited by vasoinhibin in a concentration-dependent manner (Fig. 1a). A synthetic peptide containing the HGR motif (Vi_45–51_) reproduced the inhibitory effect of vasoinhibin, whereas neither vasoinhibin nor Vi_45–51_ affected basal proliferation (Fig. 1b).

**Fig. 1.**
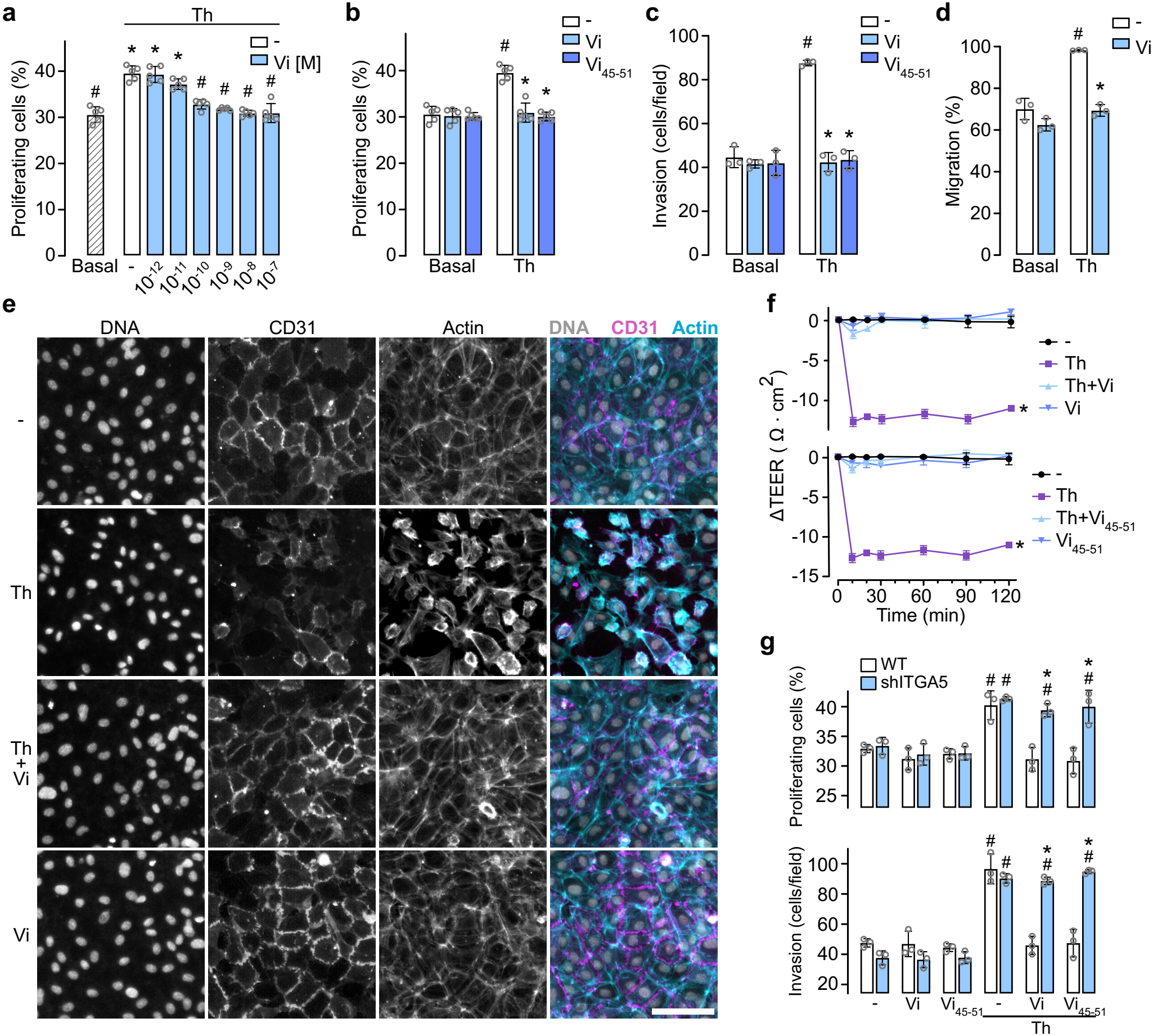
Vasoinhibin inhibits thrombin-induced angiogenic and permeability responses in endothelial cells. **(a, b)** Dose-response and single-dose effects, respectively, of vasoinhibin (Vi) and Vi_45–51_ on thrombin (Th)-induced HUVEC proliferation. **(c, d)** Effects on invasion and migration. **(e)** Representative HUVEC monolayers stained for DNA, CD31, and F-actin after Th and Vi treatment. Scale bar, 100 μm. **(f)** Changes in transendothelial electrical resistance (ΔTEER) for 120 min after Th treatment with or without Vi or Vi_45–51_. **(g)** Effects of integrin α5 silencing on Vi- and Vi_45–51_-mediated inhibition of proliferation and invasion. Unless indicated otherwise, cells received 20 nM Th and 100 nM Vi or Vi_45–51_. Data are mean ± SD. **(a)** One-way ANOVA with Dunnett’s test; *P < 0.001 vs. basal, #P < 0.001 vs. Th. **(b-d)** Two-way ANOVA with Šídák’s test; *P < 0.001 vs. −; #P < 0.001 vs. basal. **(f)** Two-way ANOVA with Dunnett’s test; *P < 0.001 vs. −. **(g)** Two-way ANOVA with Šídák’s test; *P < 0.001 vs. wild type (WT); #P < 0.001 vs. no Th.

Thrombin is also a potent inducer of endothelial invasion and migration [17]. Thrombin stimulated HUVEC invasion through the extracellular matrix, and both vasoinhibin and Vi_45–51_ abolished this process (Fig. 1c). Vasoinhibin also inhibited thrombin-induced migration (Fig. 1d). Furthermore, thrombin induced endothelial cell contraction, stress fiber formation, and disruption of intercellular junctions, all of which were largely prevented by vasoinhibin (Fig. 1e). Consistent with these findings, vasoinhibin and Vi_45–51_ prevented the rapid decrease in transendothelial electrical resistance of confluent endothelial cell monolayers induced by thrombin, indicating that both agents block thrombin-induced increase in endothelial permeability (Fig. 1f). Neither vasoinhibin nor Vi_45–51_ affected endothelial responses in the absence of thrombin.

Finally, silencing the α5 integrin subunit abolished the inhibitory effects of both vasoinhibin and Vi_45–51_ on thrombin-induced endothelial cell proliferation and invasion (Fig. 1g). These findings indicate that the interaction of vasoinhibin with integrin α5β1 through its HGR motif is required for its inhibitory effects on thrombin-induced endothelial responses, supporting a mechanism whereby vasoinhibin modulates PARs signaling.

### Vasoinhibin acts directly on cancer cells to inhibit thrombin-induced proliferation, invasion, and migration

Although cancer cells are considered unresponsive to vasoinhibin under basal conditions [12–16], endothelial cells are likewise insensitive under basal conditions and become responsive to vasoinhibin only after proangiogenic stimulation [10]. Therefore, we investigated whether thrombin stimulation similarly renders cancer cells responsive to vasoinhibin.

Thrombin increased the proliferation, invasion, and migration of MDA-MB-231 breast cancer cells. Vasoinhibin inhibited thrombin-induced proliferation in a concentration-dependent manner (Fig. 2a). Both vasoinhibin and Vi_45–51_ abolished thrombin-induced proliferation and invasion (Fig. 2b, c), and vasoinhibin prevented thrombin-induced migration (Fig. 2d). Consistent with these functional responses, thrombin stimulated cytoskeletal remodeling characterized by stress fiber formation, cell contraction, and acquisition of an invasive morphology, all of which were reduced by vasoinhibin (Fig. 2e).

**Fig. 2.**
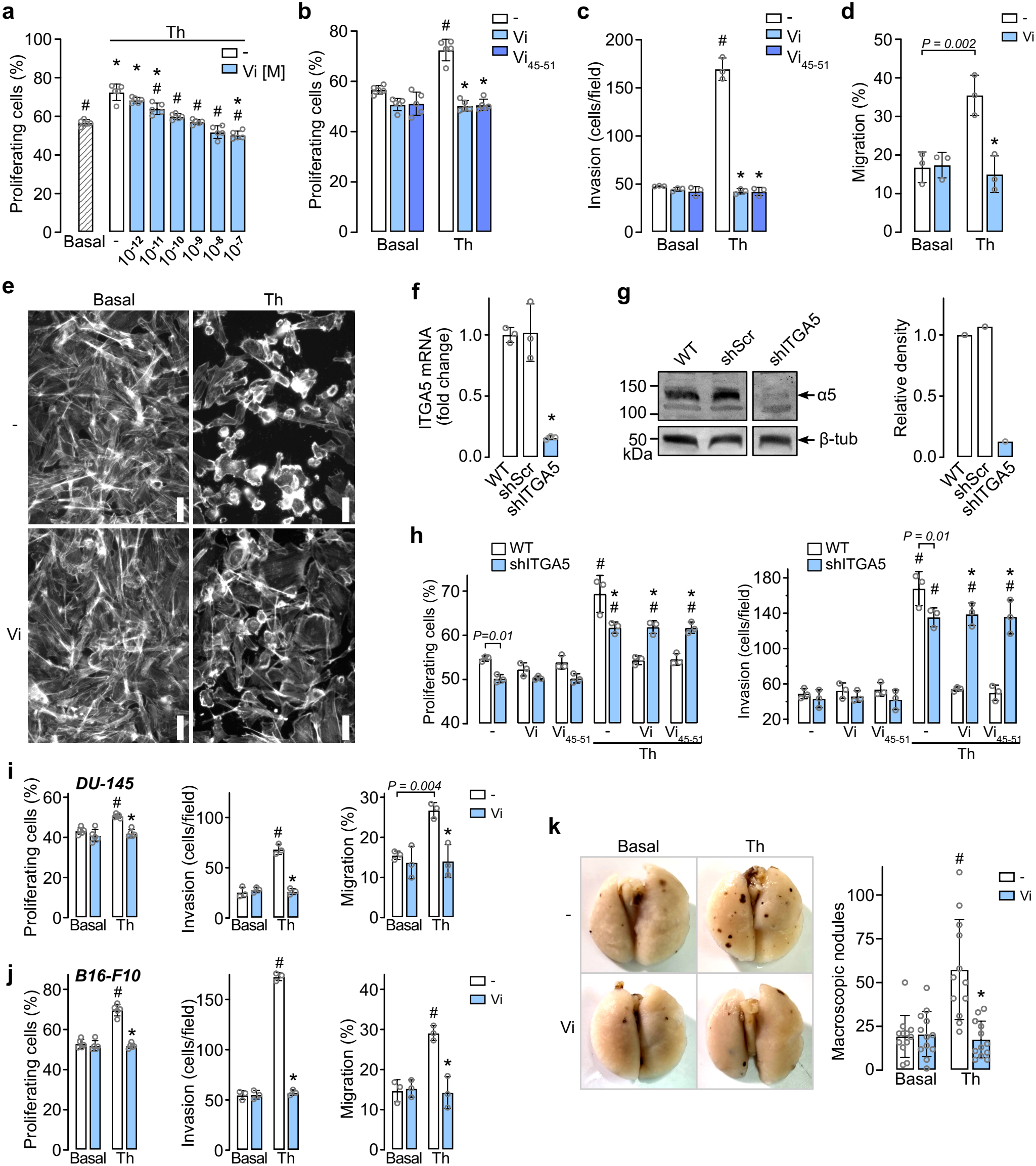
Vasoinhibin inhibits thrombin-induced cancer-cell responses. **(a, b)** Dose-response and single-dose effects, respectively, of vasoinhibin (Vi) and Vi_45–51_ on thrombin (Th)-induced MDA-MB-231 proliferation. **(c, d)** Effects on invasion and migration. **(e)** Representative F-actin staining after Th and Vi treatment. Scale bar, 50 μm. **(f, g)** Validation of *ITGA5* silencing by qPCR and immunoblotting. **(h)** Effects of integrin α5 silencing on Vi- and Vi_45–51_-mediated inhibition of proliferation and invasion. **(i, j)** Effects of Vi on Th-induced proliferation, invasion, and migration in DU-145 and B16-F10 cells, respectively. **(k)** Representative lung images and quantification of macroscopic metastatic nodules after intravenous injection of B16-F10 cells pretreated with Th and Vi. Unless indicated otherwise, cells received 20 nM Th and 100 nM Vi or Vi_45–51_. Data are mean ± SD. **(a, f, g)** One-way ANOVA with Dunnett’s test; *P ≤ 0.002 vs. basal or WT, #P < 0.001 vs. Th alone. **(b-d, h-k)** Two-way ANOVA with Šídák’s test; *P < 0.001 vs. – or WT; #P < 0.001 vs. basal.

To determine whether vasoinhibin-mediated inhibition depended on integrin α5β1, which is known to be overexpressed in different tumors [18], MDA-MB-231 cells with stable silencing of the α5 integrin subunit were examined (Fig. 2f, g). Loss of integrin α5 abolished the inhibitory effects of both vasoinhibin and Vi_45–51_ on thrombin-induced proliferation and invasion (Fig. 2h), indicating that the inhibitory effects of vasoinhibin in cancer cells, as in endothelial cells, require integrin α5β1.

We next asked whether these findings extended to other tumor types. Vasoinhibin similarly inhibited thrombin-induced proliferation, invasion, and migration of DU-145 prostate cancer cells and B16-F10 melanoma cells without affecting basal cell behavior (Fig. 2i, j). Finally, B16-F10 cells pretreated with thrombin prior to their tail-vein injection into mice exhibited an increased number of macroscopic pulmonary melanoma nodules (Fig. 2k). This increase was prevented when vasoinhibin was included in the thrombin pretreatment, demonstrating that the vasoinhibin-mediated inhibition of thrombin-induced cancer cell responses translates into reduced metastatic potential *in vivo* (Fig. 2k).

### Vasoinhibin inhibits cancer cell responses mediated by multiple PARs

To determine whether vasoinhibin selectively inhibits thrombin signaling or more broadly modulates PAR-mediated responses, we first compared its effects with those of vorapaxar, a clinically approved, selective PAR1 antagonist [19]. In MDA-MB-231 cells, vasoinhibin inhibited invasion induced by either thrombin or a selective PAR1 agonist to an extent comparable to vorapaxar. Moreover, combining vasoinhibin and vorapaxar did not further inhibit invasion (Fig. 3a), consistent with their effects converging on PAR-1 mediated responses.

**Fig. 3.**
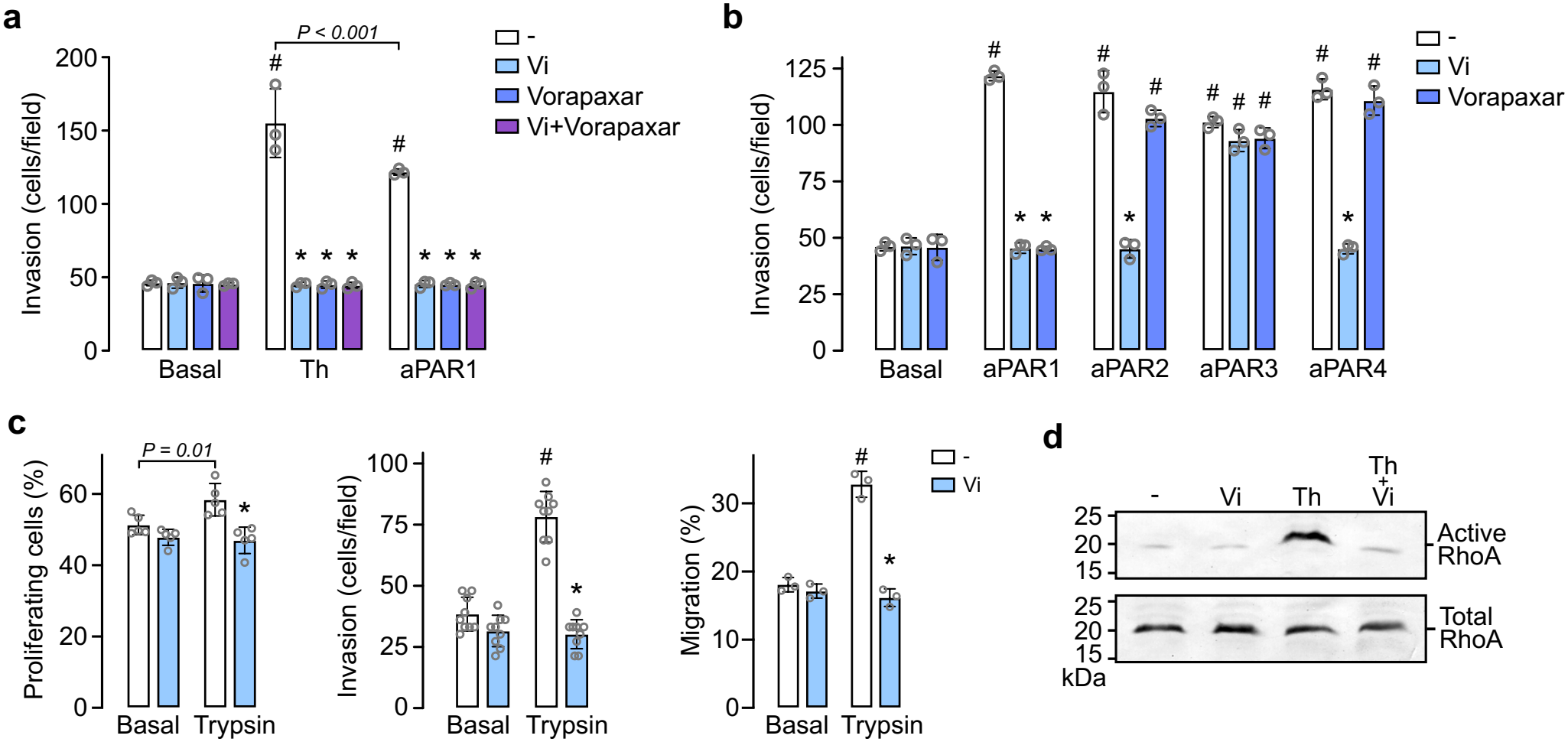
Vasoinhibin inhibits PAR-induced cancer-cell responses. **(a)** Effects of vasoinhibin (Vi) and the PAR1 antagonist vorapaxar on thrombin (Th)- and PAR1 agonist (aPAR1)-induced MDA-MB-231 invasion. **(b)** Effects of Vi and vorapaxar on invasion induced by PAR1−PAR4 agonists. **(c)** Effects of Vi on trypsin-induced MDA-MB-231 proliferation, invasion, and migration. **(d)** Active and total RhoA after Th stimulation with or without Vi. Unless otherwise indicated, cells were treated with 20 nM Th, 100 nM Vi, or 100 μM of the indicated PAR agonists. Data are mean ± SD. Two-way ANOVA followed by Šídák’s test. *P < 0.001 vs. −; #P < 0.001 vs. basal.

We next investigated whether vasoinhibin also inhibits responses to other members of the PARs family. Selective agonists for PAR1, PAR2, PAR3, and PAR4 stimulated MDA-MB-231 invasion to different extents. As expected, vorapaxar selectively inhibited PAR1-mediated invasion, whereas vasoinhibin inhibited invasion induced by PAR1, 2, and 4, but not PAR3 (Fig. 3b). Notably, PAR2 is not activated by thrombin; it is primarily activated by trypsin [2, 3]. We therefore examined whether vasoinhibin also modulates trypsin-induced responses. Trypsin stimulated MDA-MB-231 proliferation, invasion, and migration, and these responses were abolished by vasoinhibin (Fig. 3c).

Finally, to further investigate whether vasoinhibin acts downstream of PAR activation, we analyzed RhoA activation, which regulates cytoskeletal rearrangement and cell motility, following thrombin stimulation [20]. As expected, thrombin increased active RhoA levels, and vasoinhibin prevented this increase (Fig. 3d), further supporting the vasoinhibin modulation of signaling downstream of PAR activation.

## Discussion

Proteolytic enzymes regulate physiology through targeted protein cleavage, including cell-surface PAR activation and the release of bioactive ligands from precursor proteins. Thrombin, a key coagulation protease, activates PARs to promote angiogenesis and tumor progression [1–3, 5], while also cleaving prolactin to generate vasoinhibin [9], a protein that inhibits angiogenesis and tumor growth [8]. Here, we show that vasoinhibin inhibits thrombin-induced responses in endothelial and cancer cells through integrin α5β1, supporting inhibition of signaling downstream of PAR activation. Together, these observations suggest that thrombin-mediated vasoinhibin generation could provide a counter-regulatory mechanism that limits thrombin-induced cellular responses.

Vasoinhibin inhibited thrombin-stimulated endothelial cell proliferation, invasion, migration, and permeability. Similarly, it suppressed thrombin-induced proliferation, invasion, and migration of cancer cells and reduced the thrombin-enhanced lung colonization by melanoma cells. The inhibitory effects of vasoinhibin on endothelial and cancer cells were mimicked by a heptapeptide containing vasoinhibin’s HGR motif and abolished after silencing the integrin α5 subunit. Thus, consistent with findings reported for other proangiogenic factors [11], these results support the HGR-integrin α5β1 interaction as the mediator of vasoinhibin action in both cell types. Integrin α5β1 [21, 22] and PARs [3] have been linked to several signaling pathways downregulated by vasoinhibin, including the MAPK, Ras-Tiam1-Rac1-Pak1, PI3K-Akt, and PLCγ-IP3-eNOS pathways [7]. Vasoinhibin also prevented the thrombin-induced increase in RhoA activity, which may contribute to inhibited migration by altering cytoskeletal organization [3].

The inhibitory effects of vasoinhibin extended beyond thrombin to include trypsin and selective agonists of PAR1, PAR2, and PAR4, but not PAR3. Inhibition of responses elicited by PAR agonists supports the idea that vasoinhibin acts downstream of PAR signaling. PAR3’s short cytoplasmic tail may limit canonical G-protein coupling, and its signaling can involve interactions with other PARs [23, 24], potentially explaining why vasoinhibin did not inhibit PAR3 agonist-induced invasion. Together, these findings suggest that the HGR-integrin α5β1 interaction regulates signaling downstream of G protein-coupled PARs. Consistent with this idea, vasoinhibin inhibits the signaling of the GPCR bradykinin receptor [25], raising the possibility that its effects extend to other GPCRs.

Although endothelial cells are the canonical targets of vasoinhibin, its biological actions extend to other cell types, including neurons [26], astrocytes [27], synovial fibroblasts [28], and lung fibroblasts [29]. The widespread expression of PARs and integrin α5β1 suggests that these proteins mediate vasoinhibin responses across different cell types. The present study provides the first evidence that vasoinhibin directly inhibits cancer cell responses, demonstrating that its antitumor effects extend beyond the inhibition of angiogenesis. Reduced tumor growth and metastatic establishment have been previously reported in animals overexpressing vasoinhibin [16]. More recently, we demonstrated that an intravenously administered HGR-derived vasoinhibin analog reduces melanoma metastasis by preserving endothelial barrier integrity and limiting tumor cell extravasation [30]. In the present study, melanoma cells were treated *ex vivo* with thrombin, with or without vasoinhibin, and washed before intravenous injection. The observed reduction in thrombin-enhanced lung colonization demonstrates a direct effect of vasoinhibin on tumor cells themselves. Together, these findings suggest that vasoinhibin’s antimetastatic effects extend beyond its potent antiangiogenic activity, combining preservation of endothelial barrier integrity with direct suppression of tumor-cell growth and invasiveness.

PARs translate extracellular proteolysis into intracellular signaling to regulate several physiological and pathological processes [1–3]. Their therapeutic relevance is exemplified by the approval of the PAR1 antagonist vorapaxar for preventing thrombotic cardiovascular events [19, 31]. Rather than directly antagonizing PARs, our findings identify vasoinhibin as an endogenous regulator capable of restraining pathological PAR-mediated responses. The development of stable HGR-derived cyclic peptides with improved pharmacological properties, currently being investigated for retinal vascular dysfunction [32], may extend the therapeutic potential of vasoinhibin beyond pathological angiogenesis to diseases characterized by dysregulated proteolysis, fibrosis, inflammation, and cancer. Overall, these findings support the HGR–integrin α5β1 pathway as a previously unrecognized endogenous mechanism regulating pathological PAR signaling and broaden the therapeutic potential of vasoinhibin-based molecules beyond established antiangiogenic activity.

## Methods

### Reagents

Vasoinhibin was recombinantly produced [33]. The Vi_45–51_ peptide (Ac-THGRGFI-Am) was synthesized by GenScript (Piscataway, NJ). VEGF was acquired from GenScript and basic FGF from Scios, Inc. (Mountain View, CA). Human α-thrombin, trypsin, and selective agonists [PAR1 (TFLLR), PAR2 (SLIGRL), and PAR4 (GYPGQV)] were from Sigma-Aldrich (St. Louis, MO), and selective PAR3 agonist (SFNGGP) from Anaspec (Fremont, CA) and vorapaxar from Adooq Bioscience (Irvine, CA).

### Cell culture

HUVECs were isolated and cultured in F12K medium supplemented with 20% fetal bovine serum (FBS), endothelial cell growth supplement, and heparin as reported [10]. MDA-MB-231 breast carcinoma (HTB-26), DU-145 prostate carcinoma (HTB-81), and B16-F10 melanoma (CRL-6475) cells were obtained from ATCC and cultured in 10% FBS-DMEM.

### Cell proliferation

DNA synthesis was quantified by 5-ethynyl-2′-deoxyuridine (EdU) incorporation as described [10]. Cells were seeded in 96-well plates (HUVECs at 18,750 cells/cm^2^; cancer cells at 37,500 cells/cm^2^), serum-starved (HUVEC in 2% FBS for 3 h; cancer cells in 0.5% FBS overnight), and stimulated with thrombin (20 nM) in the presence or absence of 100 nM vasoinhibin or Vi_45–51_ in starvation medium. After 24 h, EdU incorporation was detected by click reaction using fluorescent Azide-Fluor 545 (Sigma-Aldrich), and values were expressed as the percentage of EdU-positive cells among total cells.

### Invasion and migration

Cell invasion and migration assays were performed as described [10]. For invasion, cells were seeded (36,000 HUVECs/cm^2^; 75,000 cancer cells/cm^2^) onto Matrigel-coated 8-µm transwell inserts under starvation conditions. Conditioned medium from differentiated 3T3-L1 was placed in the lower chamber as chemoattractant. Cells were stimulated with thrombin (20 nM), trypsin (5 nM), or PAR agonists (100 μM), with or without 100 nM vasoinhibin,Vi_45–51_, or vorapaxar. Invasion values were normalized by subtracting invasion toward non-conditioned starvation medium. After 16 h, cells invading the abluminal side were stained with Hoechst 33342 and quantified. Migration was evaluated by a scratch wound-healing assay, and wound sealing after 18 h was quantified as a percentage of wound area.

### Immunofluorescence

HUVECs were grown to confluence on coverslips and MDA-MB-231 cells were seeded (20,000 cells/cm^2^) on Millicell EZ-slides (Merck Millipore). Cells were incubated with vasoinhibin (100 nM, 50 min) before thrombin stimulation (20 nM, 10 min), fixed in 4% paraformaldehyde, permeabilized with Triton X-100, and stained for F-actin with rhodamine-phalloidin. Endothelial monolayers were immunostained for CD31 as described [11].

### Transendothelial electrical resistance (TEER)

Barrier function was evaluated by TEER as described [11]. HUVEC monolayers grown to confluence on 0.4-µm transwell inserts were treated with vasoinhibin or Vi_45–51_ (100 nM, 50 min) before adding 20 nM thrombin. TEER was monitored using the EVOM2 voltohmmeter (World Precision Instruments). Values were corrected for empty inserts and expressed as ΔTEER.

### Integrin α5 silencing

Stable knockdown of *ITGA5* in HUVECs and MDA-MB-231 cells was generated using lentiviral pLKO.1-based MISSION shRNA targeting *ITGA5* (TRCN0000029652; NM_002205; Sigma-Aldrich) and a scrambled shRNA control (Scr#1864; Addgene), and validated by qPCR and immunoblotting as described [11].

### Experimental metastasis

B16-F10 melanoma cells were incubated with or without vasoinhibin (100 nM, 50 min), then with thrombin (20 nM, 10 min). Cells were washed with PBS, detached, pelleted by centrifugation, washed twice, and injected (1 × 10^5^ cells, 200 μL) into the lateral tail vein of C57BL/6 female mice. Sixteen days later, mice were euthanized, lungs were harvested and photographed, and the number of macroscopic metastatic nodules was quantified. Mice were housed under standard laboratory conditions. Experiments were approved by the Bioethics Committee of the Institute of Neurobiology of the National University of Mexico (UNAM) according to the US National Research Council’s Guide for the Care and Use of Laboratory Animals (Eighth Edition, National Academy Press, Washington, D.C., USA).

### RhoA activation

MDA-MB-231 cells at ~80% confluence were serum-starved (0.5% FBS, 12 h), then incubated with or without vasoinhibin (100 nM, 50 min), followed by thrombin stimulation (20 nM, 10 min). Cells were washed with ice-cold PBS, lysed, and active RhoA was isolated using the RhoA/Rac1/Cdc42 Combo Activation Assay Kit (Abcam) and evaluated by immunoblotting relative to total RhoA.

### Statistical analysis

Data are presented as mean ± SD from at least three independent experiments. Statistical analyses were performed using GraphPad Prism version 11.2.0. One- or two-way ANOVA with Dunnett’s or Šídák’s test was used as specified in the figure legends; P < 0.05 was considered significant.

## Acknowledgments

We thank Xarubet Ruíz Herrera, Fernando López Barrera, Adriana González Gallardo, Martín García Servín, Alejandra Castilla León, María A. Carbajo-Mata, and Ma. Eugenia Ramos Aguilar for their technical assistance.

## References

1. Coughlin SR (2000) Thrombin signalling and protease-activated receptors. Nature 407:258–64. 10.1038/35025229

2. Ossovskaya VS, Bunnett NW (2004) Protease-activated receptors: contribution to physiology and disease. Physiol Rev 84:579–621. 10.1152/physrev.00028.2003

3. Peach CJ, Edgington-Mitchell LE, Bunnett NW, Schmidt BL (2023) Protease-activated receptors in health and disease. Physiol Rev 103:717–785. 10.1152/physrev.00044.2021

4. Wojtukiewicz MZ, Hempel D, Sierko E, et al (2015) Protease-activated receptors (PARs)-biology and role in cancer invasion and metastasis. Cancer Metastasis Rev 34:775–796. 10.1007/s10555-015-9599-4

5. Nierodzik ML, Karpatkin S (2006) Thrombin induces tumor growth, metastasis, and angiogenesis: Evidence for a thrombin-regulated dormant tumor phenotype. Cancer Cell 10:355–362. 10.1016/j.ccr.2006.10.002

6. Reddel CJ, Tan CW, Chen VM (2019) Thrombin Generation and Cancer: Contributors and Consequences. Cancers 11:100. 10.3390/cancers11010100

7. Clapp C, Thebault S, Jeziorski MC, Martínez De La Escalera G (2009) Peptide hormone regulation of angiogenesis. Physiol Rev 89:1177–1215. 10.1152/physrev.00024.2009

8. Clapp C, Thebault S, Macotela Y, et al (2015) Regulation of blood vessels by prolactin and vasoinhibins. Adv Exp Med Biol 846:83–95. 10.1007/978-3-319-12114-7_4

9. Zamora M, Robles JP, Aguilar MB, et al (2021) Thrombin Cleaves Prolactin Into a Potent 5.6-kDa Vasoinhibin: Implication for Tissue Repair. Endocrinology 162:bqab177. 10.1210/endocr/bqab177

10. Robles JP, Zamora M, Siqueiros-Marquez L, et al (2022) The HGR motif is the antiangiogenic determinant of vasoinhibin: implications for a therapeutic orally active oligopeptide. Angiogenesis 25:57–70. 10.1007/s10456-021-09800-x

11. Zamora M, Clapp C, Martínez de la Escalera G, Robles JP (2026) Integrin α5β1 mediates the inhibitory effects of vasoinhibin on angiogenesis and vascular permeability. J Biol Chem 302:110978. 10.1016/j.jbc.2025.110978

12. Bentzien F, Struman I, Martini JF, et al (2001) Expression of the antiangiogenic factor 16K hPRL in human HCT116 colon cancer cells inhibits tumor growth in Rag1(-/-) mice. Cancer Res 61:7356–62

13. Kim J, Luo W, Chen DT, et al (2003) Antitumor activity of the 16-kDa prolactin fragment in prostate cancer. Cancer Res 63:386–93

14. Faupel-Badger JM, Ginsburg E, Fleming JM, et al (2010) 16 kDa prolactin reduces angiogenesis, but not growth of human breast cancer tumors in vivo. Horm Cancer 1:71–9. 10.1007/s12672-010-0012-z

15. Nguyen NQ, Castermans K, Berndt S, et al (2011) The antiangiogenic 16K prolactin impairs functional tumor neovascularization by inhibiting vessel maturation. PLoS One 6:e27318. 10.1371/journal.pone.0027318

16. Nguyen NQ, Cornet A, Blacher S, et al (2007) Inhibition of tumor growth and metastasis establishment by adenovirus-mediated gene transfer delivery of the antiangiogenic factor 16K hPRL. Mol Ther 15:2094–100. 10.1038/sj.mt.6300294

17. Tsopanoglou NE, Maragoudakis ME (2009) The Role of Thrombin in Angiogenesis. In: Tsopanoglou NE, Maragoudakis ME (eds) Thrombin: Physiology and Disease. Springer, New York, NY, USA, pp 93–113

18. Schaffner F, Ray AM, Dontenwill M (2013) Integrin α5β1, the Fibronectin Receptor, as a Pertinent Therapeutic Target in Solid Tumors. Cancers (Basel) 5:27–47. 10.3390/cancers5010027

19. Gryka RJ, Buckley LF, Anderson SM (2017) Vorapaxar: The Current Role and Future Directions of a Novel Protease-Activated Receptor Antagonist for Risk Reduction in Atherosclerotic Disease. Drugs R D 17:65–72. 10.1007/s40268-016-0158-4

20. Beckers CML, Hinsbergh VWM van, Amerongen GP van N (2010) Driving Rho GTPase activity in endothelial cells regulates barrier integrity. Thromb Haemost 103:40–55. 10.1160/TH09-06-0403

21. Wang J, Peng H, Timur AA, et al (2021) Receptor and molecular mechanism of AGGF1 signaling in endothelial cell functions and angiogenesis. Arterioscler Thromb Vasc Biol 41:2756–2769. 10.1161/ATVBAHA.121.316867

22. Dalton AC, Shlamkovitch T, Papo N, Barton WA (2016) Constitutive Association of Tie1 and Tie2 with Endothelial Integrins is Functionally Modulated by Angiopoietin-1 and Fibronectin. PLoS One 11:e0163732. 10.1371/journal.pone.0163732

23. McLaughlin JN, Patterson MM, Malik AB (2007) Protease-activated receptor-3 (PAR3) regulates PAR1 signaling by receptor dimerization. Proc Natl Acad Sci U S A 104:5662–5667. 10.1073/pnas.0700763104

24. Adams MN, Ramachandran R, Yau M-K, et al (2011) Structure, function and pathophysiology of protease activated receptors. Pharmacol Ther 130:248–282. 10.1016/j.pharmthera.2011.01.003

25. Thebault S, González C, García C, et al (2011) Vasoinhibins Prevent Bradykinin-Stimulated Endothelial Cell Proliferation by Inactivating eNOS via Reduction of both Intracellular Ca<sup>2+</sup> Levels and eNOS Phosphorylation at Ser1179. Pharmaceuticals 4:1052–1069. 10.3390/ph4071052

26. Castillo X, Melo Z, Varela-Echavarria A, et al (2017) Vasoinhibin Suppresses the Neurotrophic Effects of VEGF and NGF in Newborn Rat Primary Sensory Neurons. Neuroendocrinology. 10.1159/000477768

27. Castillo X, Ortiz G, Arnold E, et al (2024) The influence of the prolactin/vasoinhibin axis on post-stroke lesion volume, astrogliosis, and survival. J Neuroendocrinol 36:e13415. 10.1111/jne.13415

28. Ortiz G, Ledesma-Colunga MG, Wu Z, et al (2022) Vasoinhibin is Generated and Promotes Inflammation in Mild Antigen-induced Arthritis. Endocrinology 163:. 10.1210/endocr/bqac036

29. Corbacho AM, Nava G, Eiserich JP, et al (2000) Proteolytic cleavage confers nitric oxide synthase inducing activity upon prolactin. J Biol Chem 275:13183–6. 10.1074/jbc.275.18.13183

30. Perez AL, Zamora M, Bahena M, et al (2025) The antiangiogenic peptide VIAN-c4551 inhibits lung melanoma metastasis in mice by reducing pulmonary vascular permeability. PLoS One 20:e0316983. 10.1371/journal.pone.0316983

31. Hamilton JR, Trejo J (2017) Challenges and Opportunities in Protease-Activated Receptor Drug Development. Annu Rev Pharmacol Toxicol 57:349–373. 10.1146/annurev-pharmtox-011613-140016

32. Adán-Castro E, Zamora M, Granados-Carrasco D, et al (2025) Topical ophthalmic administration of the antiangiogenic peptide VIAN-c4551 protects against experimental diabetic macular edema. Sci Rep 15:26767. 10.1038/s41598-025-12331-w

33. Galfione M, Luo W, Kim J, et al (2003) Expression and purification of the angiogenesis inhibitor 16-kDa prolactin fragment from insect cells. Protein Expr Purif 28:252–258. 10.1016/S1046-5928(02)00639-3

